# MolModa 2026: Client-side structure-based drug design in a web browser, from compound discovery to pose analysis

**DOI:** 10.64898/2026.12.03.771145

**Authors:** Nonso Nelson Duaka, Jacob D. Durrant

## Abstract

Molecular docking is a central technique in structure-based computer-aided drug design, but its software often forces a tradeoff between data privacy and usability. Locally installed programs keep data private but are often proprietary, costly, or limited to the command line. Server-based tools remove the installation burden but require users to upload proprietary data, wait in queues, and rely on the host to keep the service running. MolModa, our previously published client-side application, avoids this tradeoff by running its calculations in the web browser, on the user’s own hardware, so structures and results never leave the local machine. Here we present MolModa 2026, which extends this approach beyond docking to a more complete early-stage drug-discovery workflow. New cheminformatics tools let users assemble compound libraries via similarity, substructure, and superstructure searches, then annotate and triage the results by physicochemical descriptors and recorded bioassay activity. Further additions support protein-receptor comparison, improved visualization, and pose interpretation. A case study targeting the SARS-CoV-2 main protease illustrates the workflow. The same approach could serve other molecular-modelling tasks, demonstrating that substantive scientific computation can be performed locally in a web browser. MolModa 2026 is freely available, without login or installation, at https://molmoda.org.

## Introduction

Molecular docking, among the most widely used techniques in structure-based computer-aided drug design, predicts how a candidate small molecule binds a drug target and ranks compounds by predicted affinity [1]. In practice, the docking calculation is only one part of a larger pipeline. Before docking can begin, the user must assemble a set of candidate compounds, often by searching a chemical database for structures similar to known actives, convert those compounds from connectivity-only representations such as SMILES into protonated 3D structures, and triage molecules that are poorly drug-like or otherwise unsuitable for screening. These cheminformatics operations are carried out by software separate from the docking program itself, so running the full pipeline has traditionally required considerable technical setup. Command-line tools assume a fluency that places them out of reach for many wet-lab scientists and students; local programs with graphical user interfaces are often closed-source, expensive, or restrictively licensed; and installation on a shared cluster trades the per-user maintenance burden for reliance on system administrators and queueing delays.

To address these challenges, many research groups have developed server-based tools such as SwissDock 2024 [2], CB-Dock3 [3], SeamDock [4], PrankWeb 4 [5], and Proteins*Plus* [6,7], which have made docking and related analyses accessible to many researchers who would otherwise be unable to run them. These platforms remove the local-installation burden, but they use the browser only as a gateway to the remote hardware where the computation takes place. Consequently, users must transmit potentially proprietary structures to a third party, tolerate queueing delays, and rely on the hosting institution to keep the tool online. MolModa, our browser-based application for molecular docking [8], instead runs its calculations client-side. A simple web server sends the analysis software to the user’s browser, where it runs on the user’s own hardware, so structures and results need not be sent to an outside party [9].

Because all computation is local, the application needs no more server-side resources than a simple web page, greatly simplifying long-term maintenance.

The original MolModa performed docking and its necessary preparatory steps, but the cheminformatics and analysis tasks that surround docking still depended on separate, external programs; new users had to discover the available tools on their own; and the application offered no way to recover work lost to a browser crash or to hand a configured session to a colleague. We here present MolModa 2026, which closes these gaps with browser-native tools for compound-library assembly and annotation, protein comparison, pose interpretation, and guided onboarding. Some of these additions optionally draw on external services such as PubChem [10] and the Protein Data Bank [11], though structure preparation, docking, and visualization remain local. We compare MolModa 2026 feature by feature against the server-based tools named above, and a case study targeting the SARS-CoV-2 main protease (M^pro^) illustrates how the new tools work together. MolModa 2026 is available free of charge for academic and commercial use, without login or registration, at https://molmoda.org. The source code is released under the GNU General Public License, version 2 only (GPL-2.0-only).

## Implementation

MolModa has a single-page user interface organized into panels (Figure 1). The central panel is a tabbed workspace that displays a 3D molecular viewer, with further tabs that contain a job queue, a table of computed values (e.g., docking scores, compound properties), and a log of session activity. Supporting panels flank this workspace. On the left, the Navigator panel lists the components loaded into the current project (molecules, docking regions, etc.). On the right, the Styles panel controls how those elements are displayed, and the Information panel reports details of the currently selected element. A menu bar spans the top, grouping tools by the kind of object they act on, with separate menus for compounds, proteins, regions, and binding calculations.

**Figure 1.**
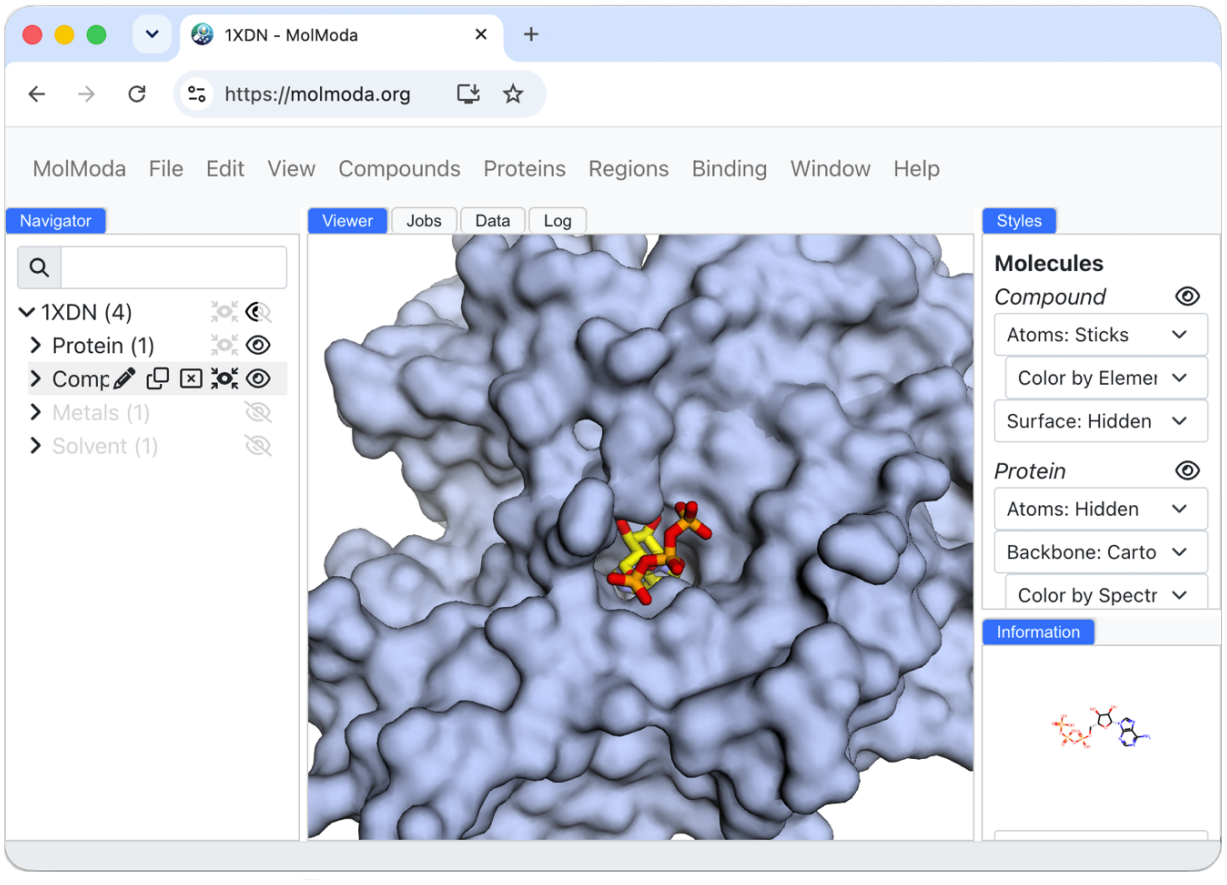
The MolModa 2026 user interface running in a web browser. The receptor (PDB ID: 1XDN) is displayed as a molecular surface, with its bound ligand shown as element-colored sticks. The Navigator panel (left) lists the components of the current project. The central panel is tabbed, with the Viewer tab active. The Jobs, Data, and Log tabs hold the job queue, a table of computed values (e.g., docking scores), and a record of session activity. The Styles panel (right) sets the representation and coloring for each component. The Information panel (lower right) shows a two-dimensional depiction of the selected compound. **Alt text:** Screenshot of the MolModa 2026 web application, showing a central three-dimensional viewer with a protein displayed as a molecular surface and a bound ligand as sticks, a Navigator panel listing project components on the left, Styles and Information panels on the right, and a menu bar across the top.

Behind this interface, MolModa relies on several established scientific programs written in C or C++, none of which was originally designed to run in a web browser (e.g., Open Babel [12] for cheminformatics, reduce [13] for protein protonation, fpocket3 [14,15] for pocket detection, US-align [16,17] for structural alignment, and AutoDock Vina [18-20] for docking). We compiled each to WebAssembly (Wasm), a portable binary format that browsers can execute at near-native speed, allowing these programs to run on the user’s own processors rather than on a remote server[15,20]. We describe the individual ports alongside the features they support in Supplementary Text S1, but the strategy itself is general: substantial C and C++ scientific software can be brought into the browser without a major rewrite, allowing the core workflow to run entirely on the user’s local machine. An automated test suite exercises each major plugin against recent releases of Chrome, Firefox, and Safari, verifying expected behavior across all three major browser engines.

### New in MolModa 2026

The docking workflow itself gained finer control and broader scope in MolModa 2026. Two changes give users greater control over compound preparation. Compound protonation and 3D coordinate generation are now separate plugins, so a crystallographic ligand can be reprotonated without disturbing its experimentally resolved pose, and coordinates can be built for a SMILES-encoded compound while protonation is held fixed. Separately, docking regions can now be derived from molecules already loaded in the workspace, providing a straightforward way to target the pocket occupied by a co-crystallized ligand. Two further changes extend the range of viable targets. The docking plugin now recognizes nucleic-acid receptors and mixed protein-nucleic acid complexes, where a pocket is formed jointly by protein and nucleic acid residues [21]. And a new protein-alignment plugin superimposes structures on a user-selected reference using a Wasm-compiled build of US-align [16,17], enabling pose comparison, side-by-side inspection of orthologs and mutants, and ensemble docking [22].

Several new features draw on external resources too large or too actively maintained to bundle with a static web application. Four of these new plugins query PubChem, a public repository of chemical structures and assay data. The first PubChem plugin retrieves compounds that are structurally similar to those already loaded in the MolModa workspace, by two-dimensional similarity, substructure, or superstructure. The other three PubChem plugins annotate selected compounds with physicochemical properties, synonyms and trade names, and recorded bioassay activity, respectively. Two further plugins draw on other external services. A protein-similarity plugin retrieves structurally related proteins from the RCSB Protein Data Bank [11] by amino-acid sequence, optionally restricting the search to ligand-bound entries and aligning the results to the query, so that a set of superimposed homologs is assembled in a single step. And an interaction-diagram plugin generates two-dimensional schematics of protein-ligand interactions through the PoseView resource [23] provided by the Proteins*Plus* server [6]. Because these plugins send user data to outside services, MolModa gates each one behind a permission plugin that names the data and the recipient before the first outbound request.

Two additions simplify the analysis of complex structures. Users can define and save custom selection-and-style visualizations, and a new panel links a protein’s one-letter residue sequence to its 3D structure. Two other additions preserve work across sessions. MolModa saves the workspace periodically to browser-local storage so an interrupted session can be recovered, and a temporary-share plugin uploads the workspace to short-lived storage on Durrant lab servers, returning an expiring URL for a collaborator or a classroom. Finally, to help new users learn how to use the application, guided tours are available to walk them through each plugin in place, highlighting the relevant interface element at each step.

Instructors can thus introduce any plugin without authoring parallel teaching materials.

Space permits only these brief descriptions of the new features. Supplementary Text S1 documents every feature in full, describing each plugin’s menu location, parameters, and intended use.

## Results and discussion

The previous version of MolModa primarily supported the docking stage of early structure-based drug design. Many of the surrounding tasks (e.g., building compound libraries, comparing proteins, analyzing docked poses) required separate software. MolModa 2026 brings those tasks into the same browser tab, so users can run an early-stage workflow from start to finish without leaving the application.

### Case study: Two rounds of optimization yield higher-scoring M^pro^ leads

To illustrate how the new tools operate in combination, we applied MolModa 2026 to the SARS-CoV-2 main protease (M^pro^), a cysteine protease essential for viral replication. M^pro^ was the target of a large-scale fragment screen at the Diamond Light Source XChem facility that produced nearly 100 fragment-bound crystal structures [24]. Fragments bind weakly because their small size affords relatively few contacts with the receptor. A standard optimization strategy is to add moieties to the core fragment that extend into adjacent subpockets, gaining new interactions while preserving the contacts that anchor the original fragment in place. We used MolModa to grow one of these fragments into larger candidate compounds and then optimized the resulting lead by similarity search.

To begin, we retrieved the 5RGI M^pro^ structure [24] from the RCSB Protein Data Bank [11] (*File → PDB ID…*). In this structure, a small fragment (ligand code U0P) occupies the active site as a non-covalent binder. To gather a set of liganded reference structures around this site, we used the protein-similarity-search plugin (*Proteins → Find Similar Proteins…*) to query the PDB for the ten ligand-bound structures with sequences most similar to 5RGI, all of them also *holo* M^pro^ structures. The plugin’s optional alignment step superimposed these M^pro^ structures onto 5RGI using the Wasm-compiled US-align engine described above. The bound ligands of all ten were clearly positioned in the same general cleft as U0P, confirming that this cleft is a consistent, druggable pocket (Figure 2A).

**Figure 2.**
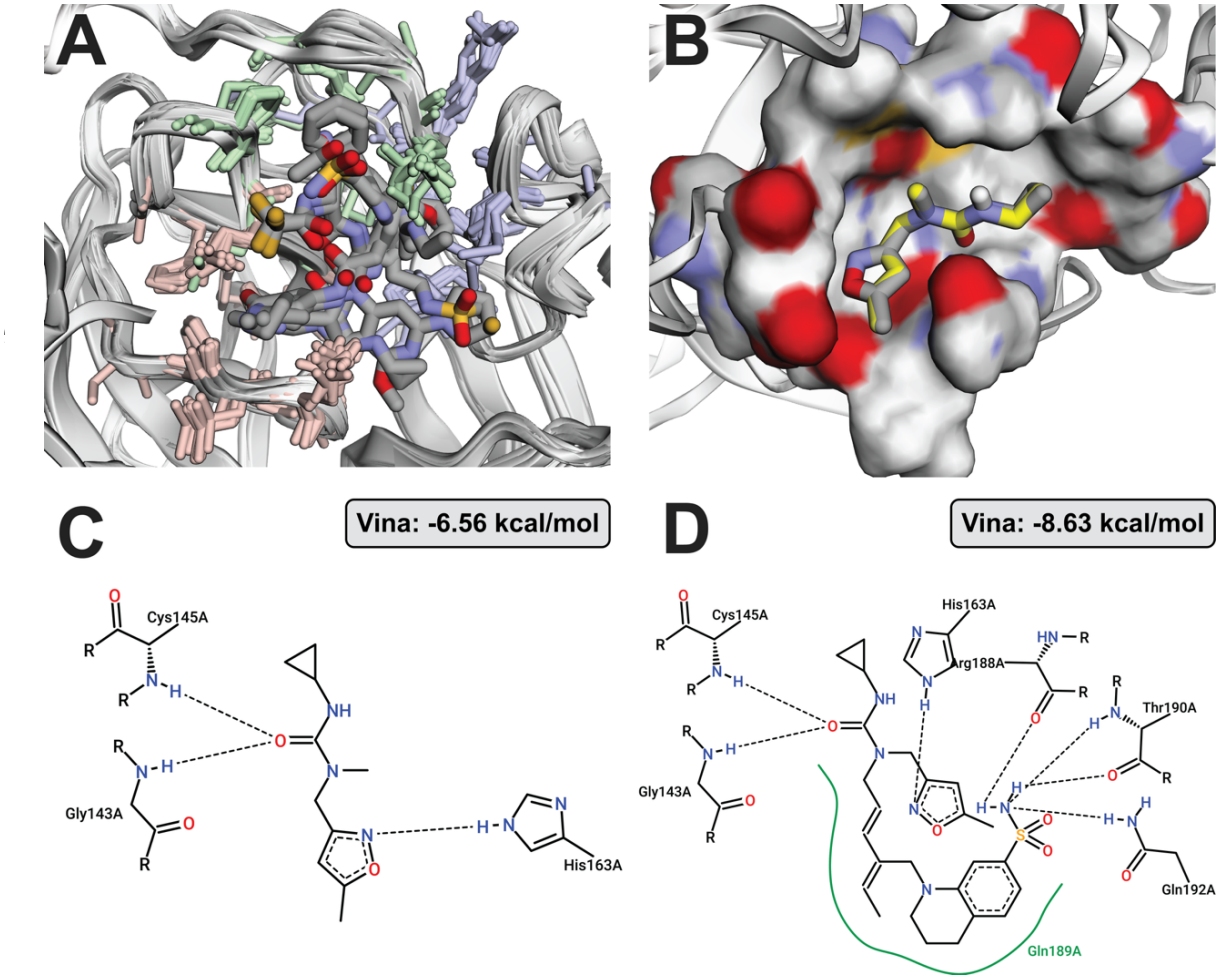
Fragment-to-lead expansion against the SARS-CoV-2 main protease (M^pro^), performed entirely within MolModa 2026. (A) Ten ligand-bound M^pro^ structures, retrieved by sequence similarity and superimposed on the fragment-bound structure 5RGI, with co-crystallized ligands shown in licorice. All ligands engage the same active-site cleft. Residues lining the S1, S2, and S4 subpockets are colored pink, light blue, and light green, respectively; S3, which is shallow and solvent-exposed, is not highlighted. (B) The parent fragment (ligand code U0P) redocked into 5RGI, recovering its crystallographic binding pose (in yellow) and so validating the docking region and settings. (C) Two-dimensional interaction diagram (PoseView) of the parent ligand, U0P. (D) Interaction diagram of the top-scoring grown analog, CID154726600, which retains the parent’s pose while extending a sulfonamide into the S3/S4 region. **Alt text:** Four-panel figure. Panel A shows ten superimposed protein structures as grey ribbons with their bound ligands as element-colored sticks, and residues lining three subpockets colored pink, light blue, and light green. Panel B shows a docked fragment in yellow overlaid on its crystallographic pose. Panels C and D are two-dimensional interaction diagrams of the parent fragment and of its top-scoring grown analog.

To assemble a focused library of compounds built around the U0P core, we used the co-crystallized fragment as a query for a substructure search via the find-similar-compounds plugin (*Compounds → Find Similar Compounds…*). A substructure search returns only compounds that contain the entire query embedded within them, such that each result is a larger molecule that incorporates the parent fragment. The search returned 25 such analogs, each loaded into the workspace with 3D coordinates generated automatically. A bioassay search (*Compounds → Bioassays…*) returned no records of measured activity for any of these analogs, suggesting they are largely uncharacterized. We then used MolModa to protonate the protein and compounds and define the docking search region around the co-crystallized fragment (see Supplementary Text S2).

We used the docking plugin (*Binding → Perform Docking/Scoring…*) to redock the parent fragment (U0P) into the defined region. Docking recovered the experimentally observed U0P pose, confirming that the defined region and default settings reproduce the known binding mode (Figure 2B). After thus validating the protocol, we similarly docked the 25 analogs. Of these compounds, eight produced docked poses with shared fragment substructures that overlaid the crystallographic U0P pose. Given this consistency with the experimentally determined binding mode, we considered these eight analogs to be the most promising starting points for further fragment-to-lead development.

All eight pose-preserving analogs scored more favorably than the parent fragment’s redocked score of −6.56 kcal/mol, averaging about 1.1 kcal/mol better, with the strongest analog (CID154726600) improving on the parent by 2.1 kcal/mol (Table 1). AutoDock Vina’s scoring function has a standard error of roughly 2 to 3 kcal/mol [19], so these values are best read as approximate rankings rather than quantitative affinity estimates.

**Table 1.** Compounds identified in the fragment-growing virtual screen.

| **C**ompound | Vina (kcal/mol) |
|---|---|
| **U0P (parent ligand)<sup>a</sup>** | −6.56 |
| **CID154726600<sup>b</sup>** | −8.63 |
| **CID176420211** | −8.05 |
| **CID154703311** | −7.86 |
| **CID154703973** | −7.68 |
| **CID87022737** | −7.51 |
| **CID86888565** | −7.36 |
| **CID116625311** | −7.19 |
| **CID116625291** | −6.88 |

Only compounds with docked poses that preserved the core U0P pose are shown.
<sup>a</sup> Parent fragment, redocking control.
<sup>b</sup> Best analog, carried into the similarity-based optimization described in Supplementary Text S3.

To examine the structural basis for these gains, we generated PoseView diagrams [23] for the parent fragment U0P and the top-scoring analog, CID154726600 (Figure 2C, D). The analog extends a sulfonamide-bearing bicyclic group beyond the footprint of the parent fragment into the S3/S4 region, where S3 is shallow and solvent-exposed [25]. There, the sulfonamide hydrogen-bonds to the Arg188, Thr190, and Gln192 backbone and the ring system packs against Gln189. At the same time, the analog retains the fragment’s anchoring contacts in the S1 subsite, where its central carbonyl oxygen accepts hydrogen bonds from the Gly143 and Cys145 backbone amides and its isoxazole nitrogen hydrogen-bonds to His163.

We subsequently used the top-scoring analog as the starting point for a second round of optimization, this time using the find-similar-compounds plugin to retrieve compounds resembling CID154726600 in overall topology rather than substructure. After docking these ten analogs into the same region and under the same settings, we found that four preserved the U0P binding mode in S1. The best of these, CID154705941, improved on the lead by a further 0.7 kcal/mol by directing an N-tosyl piperidine toward the catalytic His41 rather than into S3/S4 (see Supplementary Text S3 for full details). The scores rest on docking alone without experimental testing, so these compounds are computational candidates rather than confirmed actives. Still, the consistency of the result is encouraging. Every pose-preserving analog scored better than the parent fragment, and several improved on it substantially.

### Redocking the Astex Diverse Set reproduces crystallographic poses

To verify that the browser-based MolModa pipeline reproduces known binding modes, we redocked the 85 complexes of the Astex Diverse Set [26] using MolModa’s default parameters, with receptors assembled from the deposited protein, metals, and protonated cofactors, and docking regions sized to each crystallographic ligand plus a 5 Å margin. Eighty-one cases produced a pose of the intact ligand that could be compared to the crystallographic reference; of these, 62 (76.5%) placed the top-scoring pose within 2 Å symmetry-corrected RMSD of the crystallographic position, with a median RMSD of 0.79 Å. A complete case-by-case table, including Vina scores, is given in Supplementary Text S4 and Table S1.

### MolModa combines local execution with a breadth no comparable tool matches

To place MolModa 2026 in the context of related software, we compared it against five other browser-accessible docking tools: SwissDock 2024 [2], CB-Dock3 [3], SeamDock [4], PrankWeb 4 [5], and Proteins*Plus* [6]. We restricted the comparison to peer-reviewed tools that are free for academic use, accessible without an account or login, and built for conventional forward docking of small molecules to protein receptors. Three of the six tools are open source, and their most recent published updates range from 2021 to 2026. Supplementary Text S5 gives the full inclusion and exclusion criteria, and Supplementary Table S3 compares the six tools across twenty-four features spanning deployment, data privacy, docking engines, compound and protein preparation, region definition, visualization, and maintenance.

Two differences stand out. First, every compared tool except MolModa 2026 performs docking on a remote server, which requires users to upload their receptor and ligand structures. Potentially proprietary or unpublished data thus pass to an outside service the user does not control, where structures are retained for periods ranging from one day to five years. MolModa 2026 avoids this transfer by running the calculation on the user’s own hardware, so no data leave the local machine except what the user chooses to send to the opt-in services described above, each gated by the permission plugin. Local execution also avoids server queues and usage quotas.

The second difference is functional scope. Most of the compared tools focus on docking and add at most one or two of the surrounding preparation and analysis steps. Only MolModa supports docking more than five compounds in a single run, and only MolModa offers PubChem-based compound annotation and sequence-based retrieval of related PDB structures. Proteins*Plus* [6] is arguably the exception in that, like MolModa, it gathers many structure-based design tools within a single browser interface; indeed, MolModa uses the Proteins*Plus* PoseView service [23] to generate interaction diagrams. The two platforms differ in two respects, however. ProteinsPlus relies on proprietary components that cannot be examined or extended, whereas MolModa is fully open source under GPL-2.0-only. And MolModa adds capabilities ProteinsPlus has not yet incorporated, such as the compound-annotation and structure-retrieval plugins noted above.

## Conclusions

The same on-device design behind MolModa’s strengths also sets its limits. First, the largest virtual screens are best run on dedicated clusters with far more compute than any single workstation can provide. Second, a browser-specific constraint applies as well, in that the results and molecules loaded into MolModa must fit within the browser’s main-thread memory, typically a few gigabytes on desktop machines and considerably less on mobile devices. MolModa is therefore not well suited to high-throughput screens of many thousands of compounds. Finally, some optional plugins only work when PubChem, the Protein Data Bank, and the Proteins*Plus* server are reachable, though the core features, including structure preparation, docking, and visualization, run independently of any external service.

Within those limits, MolModa demonstrates that a browser-based application can support a typical early-stage structure-based drug design workflow, from compound discovery through post-docking analysis, without requiring users to send their data to a remote server. We expect this combination of breadth and local execution to be useful in research settings, where collaborators and students often need a tool they can pick up immediately, and in the classroom, where installation barriers have long limited student adoption. Future work will add lead-optimization and advanced visualization tools that build on our lab’s prior work [27-33].

More broadly, we show that established C and C++ scientific software can be compiled to WebAssembly, provided its memory, threading, and hardware requirements fall within the limits the browser imposes. We are hopeful that calculations now divided among command-line tools, desktop applications, and remote servers will increasingly be ported to the browser, where they can run on the user’s own hardware and under the user’s direct control.

## Data availability

MolModa 2026 is available at https://molmoda.org without registration or installation. This website is free and open to all users and there is no login requirement. The source code is available at https://github.com/durrantlab/molmoda under the GNU General Public License, version 2 only (GPL-2.0-only), and is archived at DOI 10.5281/zenodo.21795604. Full details of the software, its dependencies, and its requirements are given in the Supplementary Data. All structures used in the case study are publicly available. The receptor structure is deposited in the RCSB Protein Data Bank under accession 5RGI, and all compounds are catalogued in PubChem under the identifiers listed in Table 1 and Table S2.

## Supplementary data

Supplementary Data are available at NAR Online.

## Acknowledgements

The corresponding author used Anthropic’s Claude and Google’s Gemini to expand on the pre-existing MolModa codebase, helping to write new plugins and refactor existing routines. Code functionality was verified against the project’s automated test suite. He also used Claude to produce a first draft of the manuscript from his outline via directed rounds of expansion and revision; to gather the feature, licensing, and data-retention information compared in Supplementary Table S3; to write the scripts that ran and scored the Astex redocking benchmark; and to assist with background research. He verified the factual claims; the Supplementary Table S3 entries against the relevant tool’s documentation, publications, and live web instance; and the references against their primary sources. The authors take full responsibility for the manuscript and the software.

## Author contributions

Jacob D. Durrant (Conceptualization [lead], Methodology [lead], Software [lead], Investigation [lead], Formal analysis [lead], Visualization [lead], Funding acquisition [lead], Supervision [lead], Writing – original draft [lead], Writing – review & editing [equal]), Nonso Nelson Duaka (Methodology [supporting], Software [supporting], Writing – review & editing [equal]). N.N.D. developed early Python prototypes of the code that interfaces with PubChem, working out many of the practical details and quirks of the PubChem API; J.D.D. then adapted this work into the corresponding MolModa plugins. All authors reviewed the manuscript prior to submission.

## References

1. Paggi, J.M., Pandit, A. and Dror, R.O. (2024) The Art and Science of Molecular Docking. Annu Rev Biochem, 93, 389–410. 10.1146/annurev-biochem-030222-120000 http://www.ncbi.nlm.nih.gov/pmc/articles/PMC13198409 http://www.ncbi.nlm.nih.gov/pubmed/38594926

2. Bugnon, M., Rohrig, U.F., Goullieux, M. et al. (2024) SwissDock 2024: major enhancements for small-molecule docking with Attracting Cavities and AutoDock Vina. Nucleic Acids Res, 52, W324–W332. 10.1093/nar/gkae300 http://www.ncbi.nlm.nih.gov/pmc/articles/PMC11223881 http://www.ncbi.nlm.nih.gov/pubmed/38686803

3. Liu, Y., Ding, J., Gan, J. et al. (2026) CB-Dock3: an enhanced web server for protein-ligand blind docking. Nucleic Acids Res, 54, W238–W245. 10.1093/nar/gkag417 http://www.ncbi.nlm.nih.gov/pmc/articles/PMC13355045 http://www.ncbi.nlm.nih.gov/pubmed/42087554

4. Murail, S., de Vries, S.J., Rey, J. et al. (2021) SeamDock: An Interactive and Collaborative Online Docking Resource to Assist Small Compound Molecular Docking. Front Mol Biosci, 8, 716466. 10.3389/fmolb.2021.716466 http://www.ncbi.nlm.nih.gov/pmc/articles/PMC8484321 http://www.ncbi.nlm.nih.gov/pubmed/34604303

5. Polak, L., Skoda, P., Riedlova, K. et al. (2025) PrankWeb 4: a modular web server for protein-ligand binding site prediction and downstream analysis. Nucleic Acids Res, 53, W466–W471. 10.1093/nar/gkaf421 http://www.ncbi.nlm.nih.gov/pmc/articles/PMC12230715 http://www.ncbi.nlm.nih.gov/pubmed/40384566

6. Ehrt, C., Schulze, T., Graef, J. et al. (2025) ProteinsPlus: a publicly available resource for protein structure mining. Nucleic Acids Res, 53, W478–W484. 10.1093/nar/gkaf377 http://www.ncbi.nlm.nih.gov/pmc/articles/PMC12230695 http://www.ncbi.nlm.nih.gov/pubmed/40326518

7. Schoning-Stierand, K., Diedrich, K., Ehrt, C. et al. (2022) ProteinsPlus: a comprehensive collection of web-based molecular modeling tools. Nucleic Acids Res, 50, W611–W615. 10.1093/nar/gkac305 http://www.ncbi.nlm.nih.gov/pmc/articles/PMC9252762 http://www.ncbi.nlm.nih.gov/pubmed/35489057

8. Kochnev, Y., Ahmed, M., Maldonado, A.M. et al. (2024) MolModa: accessible and secure molecular docking in a web browser. Nucleic Acids Res, 52, W498–W506. 10.1093/nar/gkae406 http://www.ncbi.nlm.nih.gov/pmc/articles/PMC11223821 http://www.ncbi.nlm.nih.gov/pubmed/38783339

9. Wang, A. and Durrant, J.D. (2022) Open-Source Browser-Based Tools for Structure-Based Computer-Aided Drug Discovery. Molecules, 27, 4623. 10.3390/molecules27144623 http://www.ncbi.nlm.nih.gov/pmc/articles/PMC9319651 http://www.ncbi.nlm.nih.gov/pubmed/35889494

10. Kim, S., Chen, J., Cheng, T. et al. (2025) PubChem 2025 update. Nucleic Acids Res, 53, D1516–D1525. 10.1093/nar/gkae1059 http://www.ncbi.nlm.nih.gov/pmc/articles/PMC11701573 http://www.ncbi.nlm.nih.gov/pubmed/39558165

11. Burley, S.K., Bhatt, R., Bhikadiya, C. et al. (2025) Updated resources for exploring experimentally-determined PDB structures and Computed Structure Models at the RCSB Protein Data Bank. Nucleic Acids Res, 53, D564–D574. 10.1093/nar/gkae1091 http://www.ncbi.nlm.nih.gov/pmc/articles/PMC11701563 http://www.ncbi.nlm.nih.gov/pubmed/39607707

12. O’Boyle, N.M., Banck, M., James, C.A. et al. (2011) Open Babel: An open chemical toolbox. J Cheminform, 3, 33. 10.1186/1758-2946-3-33 http://www.ncbi.nlm.nih.gov/pmc/articles/PMC3198950 http://www.ncbi.nlm.nih.gov/pubmed/21982300

13. Word, J.M., Lovell, S.C., Richardson, J.S. et al. (1999) Asparagine and glutamine: using hydrogen atom contacts in the choice of side-chain amide orientation. J Mol Biol, 285, 1735–1747. 10.1006/jmbi.1998.2401 http://www.ncbi.nlm.nih.gov/pubmed/9917408

14. Le Guilloux, V., Schmidtke, P. and Tuffery, P. (2009) Fpocket: an open source platform for ligand pocket detection. BMC Bioinformatics, 10, 168. 10.1186/1471-2105-10-168 http://www.ncbi.nlm.nih.gov/pmc/articles/PMC2700099 http://www.ncbi.nlm.nih.gov/pubmed/19486540

15. Kochnev, Y. and Durrant, J.D. (2022) FPocketWeb: protein pocket hunting in a web browser. J Cheminform, 14, 58. 10.1186/s13321-022-00637-0 http://www.ncbi.nlm.nih.gov/pmc/articles/PMC9414105 http://www.ncbi.nlm.nih.gov/pubmed/36008829

16. Zhang, C. and Pyle, A.M. (2022) A unified approach to sequential and non-sequential structure alignment of proteins, RNAs, and DNAs. iScience, 25, 105218. 10.1016/j.isci.2022.105218 http://www.ncbi.nlm.nih.gov/pmc/articles/PMC9557024 http://www.ncbi.nlm.nih.gov/pubmed/36248743

17. Zhang, C., Shine, M., Pyle, A.M. et al. (2022) US-align: universal structure alignments of proteins, nucleic acids, and macromolecular complexes. Nat Methods, 19, 1109–1115. 10.1038/s41592-022-01585-1 http://www.ncbi.nlm.nih.gov/pubmed/36038728

18. Eberhardt, J., Santos-Martins, D., Tillack, A.F. et al. (2021) AutoDock Vina 1.2.0: New Docking Methods, Expanded Force Field, and Python Bindings. J Chem Inf Model, 61, 3891–3898. 10.1021/acs.jcim.1c00203 http://www.ncbi.nlm.nih.gov/pmc/articles/PMC10683950 http://www.ncbi.nlm.nih.gov/pubmed/34278794

19. Trott, O. and Olson, A.J. (2010) AutoDock Vina: improving the speed and accuracy of docking with a new scoring function, efficient optimization, and multithreading. J Comput Chem, 31, 455–461. 10.1002/jcc.21334 http://www.ncbi.nlm.nih.gov/pmc/articles/PMC3041641 http://www.ncbi.nlm.nih.gov/pubmed/19499576

20. Kochnev, Y., Hellemann, E., Cassidy, K.C. et al. (2020) Webina: an open-source library and web app that runs AutoDock Vina entirely in the web browser. Bioinformatics, 36, 4513–4515. 10.1093/bioinformatics/btaa579 http://www.ncbi.nlm.nih.gov/pmc/articles/PMC7575045 http://www.ncbi.nlm.nih.gov/pubmed/32559277

21. Drwal, M.N., Agama, K., Wakelin, L.P. et al. (2011) Exploring DNA topoisomerase I ligand space in search of novel anticancer agents. PLoS One, 6, e25150. 10.1371/journal.pone.0025150 http://www.ncbi.nlm.nih.gov/pmc/articles/PMC3178613 http://www.ncbi.nlm.nih.gov/pubmed/21966440

22. Amaro, R.E., Baudry, J., Chodera, J. et al. (2018) Ensemble Docking in Drug Discovery. Biophys J, 114, 2271–2278. 10.1016/j.bpj.2018.02.038 http://www.ncbi.nlm.nih.gov/pmc/articles/PMC6129458 http://www.ncbi.nlm.nih.gov/pubmed/29606412

23. Stierand, K., Maass, P.C. and Rarey, M. (2006) Molecular complexes at a glance: automated generation of two-dimensional complex diagrams. Bioinformatics, 22, 1710–1716. 10.1093/bioinformatics/btl150 http://www.ncbi.nlm.nih.gov/pubmed/16632493

24. Douangamath, A., Fearon, D., Gehrtz, P. et al. (2020) Crystallographic and electrophilic fragment screening of the SARS-CoV-2 main protease. Nat Commun, 11, 5047. 10.1038/s41467-020-18709-w http://www.ncbi.nlm.nih.gov/pmc/articles/PMC7542442 http://www.ncbi.nlm.nih.gov/pubmed/33028810

25. Blankenship, L.R., Yang, K.S., Vulupala, V.R. et al. (2024) SARS-CoV-2 Main Protease Inhibitors That Leverage Unique Interactions with the Solvent Exposed S3 Site of the Enzyme. ACS Med Chem Lett, 15, 950–957. 10.1021/acsmedchemlett.4c00146 http://www.ncbi.nlm.nih.gov/pmc/articles/PMC11181478 http://www.ncbi.nlm.nih.gov/pubmed/38894905

26. Hartshorn, M.J., Verdonk, M.L., Chessari, G. et al. (2007) Diverse, high-quality test set for the validation of protein-ligand docking performance. J Med Chem, 50, 726–741. 10.1021/jm061277y http://www.ncbi.nlm.nih.gov/pubmed/17300160

27. Cassidy, K.C., Sefcik, J., Raghav, Y. et al. (2020) ProteinVR: Web-based molecular visualization in virtual reality. PLoS Comput Biol, 16, e1007747. 10.1371/journal.pcbi.1007747 http://www.ncbi.nlm.nih.gov/pmc/articles/PMC7147804 http://www.ncbi.nlm.nih.gov/pubmed/32231351

28. Durrant, J.D., Amaro, R.E. and McCammon, J.A. (2009) AutoGrow: a novel algorithm for protein inhibitor design. Chem Biol Drug Des, 73, 168–178. 10.1111/j.1747-0285.2008.00761.x http://www.ncbi.nlm.nih.gov/pmc/articles/PMC2724963 http://www.ncbi.nlm.nih.gov/pubmed/19207419

29. Durrant, J.D., Lindert, S. and McCammon, J.A. (2013) AutoGrow 3.0: an improved algorithm for chemically tractable, semi-automated protein inhibitor design. J Mol Graph Model, 44, 104–112. 10.1016/j.jmgm.2013.05.006 http://www.ncbi.nlm.nih.gov/pmc/articles/PMC3842281 http://www.ncbi.nlm.nih.gov/pubmed/23792207

30. Garcia-Jacas, C.R., Green, H., Wierbowski, S.D. et al. (2026) Precision fragment addition: domain-specific DeepFrag2 models for smarter lead optimization. Digit Discov, 5, 1340–1350. 10.1039/d5dd00425j http://www.ncbi.nlm.nih.gov/pmc/articles/PMC12935096 http://www.ncbi.nlm.nih.gov/pubmed/41756346

31. Green, H. and Durrant, J.D. (2021) DeepFrag: An Open-Source Browser App for Deep-Learning Lead Optimization. J Chem Inf Model, 61, 2523–2529. 10.1021/acs.jcim.1c00103 http://www.ncbi.nlm.nih.gov/pmc/articles/PMC8243318 http://www.ncbi.nlm.nih.gov/pubmed/34029094

32. Green, H., Koes, D.R. and Durrant, J.D. (2021) DeepFrag: a deep convolutional neural network for fragment-based lead optimization. Chem Sci, 12, 8036–8047. 10.1039/d1sc00163a http://www.ncbi.nlm.nih.gov/pmc/articles/PMC8208308 http://www.ncbi.nlm.nih.gov/pubmed/34194693

33. Spiegel, J.O. and Durrant, J.D. (2020) AutoGrow4: an open-source genetic algorithm for de novo drug design and lead optimization. J Cheminform, 12, 25. 10.1186/s13321-020-00429-4 http://www.ncbi.nlm.nih.gov/pmc/articles/PMC7165399 http://www.ncbi.nlm.nih.gov/pubmed/33431021

