## Supplementary for "MolModa 2026: Client-side structure-based drug design in a web browser, from compound discovery to pose analysis"

### Supplementary Data

#### Supplementary Text S1. MolModa 2026 feature reference

##### The updated docking workflow offers more control and broader scope

Molecular docking is the task MolModa was originally built to perform. The current version expands each stage of the workflow, giving users finer control over compound and protein preparation, more ways to define the docking region, and support for a wider range of receptors.

###### *MolModa now separates compound protonation and coordinate generation*

MolModa’s compound-preparation tools are largely unchanged from the previous version. Users can still introduce small-molecule compounds into the workspace by loading them from disk (*File → Open…*), importing them by name from PubChem (*File → PubChem…*), pasting structures from the clipboard in any of several popular formats (*Edit → Paste*), or typing molecular text directly (*File → Molecular Text…*). Compounds can also be drawn from scratch (*File → Draw…*) or modified (*Compounds → Edit Compound…*) via a 2D structure editor built on the Kekule.js cheminformatics toolkit [1].

MolModa also carries over tools for preparing imported compound(s) for docking. In a typical docking workflow, one must (1) add hydrogen atoms as appropriate for a chosen pH and (2) assign 3D coordinates when the source file format (e.g., a SMILES string) specifies only chemical connectivity. MolModa continues to perform both these steps using a Wasm-compiled build of Open Babel [2,3], but the user-facing organization of the tools has changed. The previous version combined protonation and 3D coordinate generation into a single plugin, while the current version splits them into two (*Compounds → Compound Protonation…* and *Compounds → Rebuild Compounds…*). The split gives users finer control over each step. Users can reprotonate a compound while leaving its coordinates untouched (e.g., when adjusting a crystallographic ligand’s protonation state without disturbing its experimentally resolved pose). Conversely, they can generate atomic coordinates while holding protonation fixed (e.g., when preparing a SMILES-encoded compound that lacks 3D coordinates).

###### *Protein preparation now supports structural comparison*

The methods for importing receptor structures are carried over from the previous version. Users can load a protein structure from disk (*File → Open…*), fetch one from the Protein Data Bank (*File → PDB ID…*) or the AlphaFold Database (*File → AlphaFold…*), paste from the clipboard in any of several popular formats (*Edit → Paste*), or type molecular text directly (*File → Molecular Text…*). As with compounds, users can also add hydrogen atoms to loaded protein structures. The protein-protonation plugin (*Proteins → Protein Protonation…*), retained unchanged from previous versions, uses a Wasm-compiled version of reduce [4] to add hydrogen atoms and flip appropriate histidine, glutamine, and asparagine sidechains so as to optimize hydrogen-bond networks.

New to MolModa is a protein structural-alignment plugin (*Proteins → Align Proteins…*) that uses a Wasm-compiled version of US-align [5,6] to superimpose multiple protein structures onto a user-selected reference protein. Such alignment is useful in several contexts. For example, aligned structures allow users to easily (1) compare docked poses against crystallographic references, (2) examine the binding pockets of orthologs and mutants side by side, and (3) perform ensemble docking [7].

##### *Docking regions can be defined more flexibly*

Most docking protocols require the user to specify a receptor region in which to search for poses, often one encompassing a known binding pocket. A correctly placed docking region focuses the calculation on the biologically relevant pocket and improves both speed and accuracy; a poorly placed region forces the calculation to sample irrelevant parts of the surface and can yield high-scoring poses in sites the user never intended to target.

MolModa’s pocket-detection plugin (*Proteins → Detect Pockets…)*, retained from the previous version, identifies candidate binding pockets from the geometry of the receptor surface using a Wasm-compiled build of fpocket3 [8], first ported to the browser as part of our FPocketWeb web application [9]. MolModa automatically places docking regions around each fpocket3-identified pocket. Additionally, MolModa retains the previous version’s manual region plugin (*Regions → New Region…*), which allows users to create and adjust docking regions by hand.

New to MolModa is a third plugin (*Regions → Region From Molecule(s)…*) that derives a region from a user-selected set of molecules already loaded in the workspace (proteins, ligands, or other structures), with optional padding. This selection-based approach is most useful when a co-crystallized ligand is already present in the workspace, and one wishes to dock new compounds into the same pocket.

##### *Docking extends to nucleic-acid receptors*

MolModa’s underlying docking engine continues to be the Wasm-compiled version of AutoDock Vina 1.2.3 (Vina) used in the previous version [2], which we first ported to the browser as part of our Webina app [10]. In the current version, the docking plugin has been extended to recognize nucleic-acid receptors in addition to proteins. The plugin also handles mixed protein-nucleic acid complexes, where a binding pocket is formed jointly by protein and nucleic acid residues. Such druggable pockets occur, for example, at protein-DNA interfaces in transcription-factor complexes [11].

#### New features draw on external services that are too large to bundle locally

Several new MolModa features leverage external services (e.g., PubChem [12], the RCSB Protein Data Bank [13], and the Proteins*Plus* PoseView server [14]) that are too large or too actively maintained to be packaged with a static web application.

##### *Four PubChem plugins turn a single compound into a prioritized compound library*

As in the previous version [2], MolModa 2026 allows users to retrieve a single structure from PubChem by compound name (*File → PubChem…*). To this single-compound import we have added four new PubChem plugins that together turn the application into a client for chemical database searching and compound annotation, allowing users to assemble and triage whole virtual compound libraries without leaving the browser.

The find-similar-compounds plugin (*Compounds → Find Similar Compounds…*) considers one or more compounds already in the workspace and searches PubChem for related compounds by two-dimensional (Tanimoto) similarity, substructure, or superstructure, subject to user-set thresholds and result-count limits. Because PubChem does not rank its similarity hits by degree of similarity, the plugin intentionally requests more candidates than the user’s stated limit, ranks them locally, and selects the top matches. In similarity mode, MolModa computes Morgan fingerprints for the query and each candidate using RDKit (compiled to WebAssembly by others [15,16]), scores every pair by Tanimoto coefficient on the user’s own machine, and retains the highest-scoring compounds up to the requested limit. In substructure and superstructure modes, candidates are instead ranked by how closely their heavy-atom count approaches that of the query, favoring the nearest structural neighbors. The plugin loads any matching compounds directly into the workspace, using Open Babel to remove salts and assign 3D atomic coordinates automatically.

Three other PubChem-powered plugins annotate user-selected compounds. One records physicochemical properties (*Compounds → Compound Properties…*) such as XLogP, topological polar surface area, and hydrogen-bond donor and acceptor counts. A second adds synonyms and trade names (*Compounds → Compound Names…*), and a third lists each compound’s known activities, if any (*Compounds → Bioassays…*).

These four plugins allow users to move from a single starting compound to a targeted compound library without leaving the application. A typical workflow might begin with a known active loaded into MolModa. The find-similar-compounds plugin returns related compounds ready for docking; the compound-properties plugin populates a sortable table of descriptors; the bioassays plugin flags compounds already tested experimentally (potential controls); and the compound-names plugin resolves trade names and database identifiers for follow-up literature searches.

##### *Sequence-based PDB search enables cross-species and selectivity analyses*

MolModa also includes a new protein-similarity-search plugin (*Proteins → Find Similar Proteins…*) that uses a protein’s amino-acid sequence (extracted from a loaded protein or provided as a FASTA string) to query the RCSB Protein Data Bank [13] for proteins with similar sequences. Users may also restrict the search to structures that include a co-crystallized small-molecule ligand. Returned proteins can optionally be structurally aligned to the query structure using the same Wasm-compiled US-align engine described above, producing a set of superimposed structures in a single workflow.

The protein-similarity-search plugin supports receptor-centric analyses beyond those possible with previous versions of MolModa. For example, once a set of related receptors has been collected and aligned in the workspace, the user can easily dock a compound against all of them to predict its activity across species (cross-species docking) or to compare binding at the intended target against close homologs (selectivity analysis). Further, restricting the search to ligand-bound structures is useful when the query receptor has no known binding site of its own; because related proteins tend to share pocket locations, a ligand bound to a homolog often indicates where a compound might bind the query receptor as well.

##### *PoseView diagrams summarize protein–ligand interactions at a glance*

MolModa 2026 includes the new PoseView plugin (*Binding → Interaction Diagram…*), which generates a 2D schematic of a protein-ligand complex using the online PoseView resource [17], accessed programmatically through the Proteins*Plus* web server [14]. The schematic shows protein-ligand hydrogen bonds, hydrophobic contacts, and other interactions at a glance, allowing researchers to easily interpret a compound’s binding mode. The diagram is rendered in a popup window with buttons that allow users to save the publication-ready image.

##### *A permission gate keeps users in control of what data leaves their local machines*

Data privacy was a foundational concern in the original version of MolModa; the third-party integrations described here, which optionally send some user data to outside services, raise new privacy considerations. To help users manage this risk, MolModa introduces a permission plugin that prompts the user before the first outbound request to any external service such as PubChem. The prompt identifies the data to be transmitted as well as the service itself and asks the user whether to allow the request. The decision to allow is retained for the session, and, if cookies are enabled, persists across sessions. Users may revoke that permission at any time through the *MolModa → Settings…* plugin. While the responsibility for handling sensitive data ultimately rests with the user, we are hopeful that these safeguards will keep users informed and in control of what information leaves their machine.

The same permission framework governs an opt-in Google Analytics integration. When enabled by the user, this feature reports aggregate activity (such as which plugins are invoked) to Google’s servers to support grant reporting and continued development. Importantly, it transmits no user-supplied structures, sequences, docking results, or other scientific data, and it is entirely opt-in.

#### Visualization is now more customizable and navigable

Molecular visualization continues to be central in MolModa 2026. The 3Dmol.js [18] viewer and Styles panel are carried over with only minor updates, as is the two-dimensional depiction of compounds rendered from SMILES strings, now generated using RDKit.js [15,16]. We have also added two new features: a custom-visualization system and a protein sequence viewer.

##### *Custom visualizations and residue macros let users define reusable selections*

MolModa adds a custom-visualization system that allows users to define and save their own selection-and-style combinations, beyond the fixed set of styles offered by the previous version. A user can, for example, create a custom visualization that colors all tryptophan residues gray and all arginine residues blue. Selections may also be specified using residue-name macros (i.e., short keywords that expand to a chemically meaningful group of residues). Custom visualizations are created and managed under the Custom Visualizations heading of the Styles panel, where each can be toggled on and off, edited, or deleted.

##### *An amino-acid sequence panel connects residue sequences to 3D structure*

MolModa 2026 includes a new panel that shows the one-letter residue sequence of any selected protein. Clicking a residue in the sequence panel highlights it in the 3D viewer and vice versa, letting users move quickly between sequence and structure. This feature is particularly helpful when users wish to navigate to a specific residue (e.g., an active-site residue described in the literature).

#### New persistence features protect long sessions and ease handoff

A MolModa session can extend over hours as users iterate through preparation, docking, and analysis. Several new features help users preserve that work by guarding against unexpected interruptions and easing handoff to others. Alongside the save-and-reopen plugins carried over from the original version (*File → Save…* and *File → Open…*), MolModa adds several persistence tools that improve local session handling and sharing.

##### *Periodic local saves allow users to recover work after a crash or a closed tab*

A crash or an accidental tab closure can wipe out hours of work. To guard against such interruptions, MolModa periodically saves the current workspace to the browser’s local storage (i.e., browser-associated persistent storage on the user’s own machine), so an interrupted session can be recovered. The next time the user opens MolModa in the same browser, the application offers to restore the previous session or start fresh.

##### *Temporary sharable links simplify collaboration and classroom handoff*

Session sharing was possible in earlier versions of MolModa in that a user could save the workspace as a *.molmoda* file (*File → Save…*) and send it to a collaborator, but this approach is cumbersome for quick exchanges and classroom use. To streamline these handoffs, MolModa adds the temporary-share plugin (*File → Share…*), which uploads the current workspace to short-lived storage on Durrant lab servers and returns a sharable, temporary URL, also presented as a QR code. Opening the URL (or scanning the code) retrieves the workspace, letting the recipient inspect, modify, or re-run the analysis exactly as the original user left it. Shared sessions expire automatically after a set interval, after which the link returns a clear error. Because anyone holding the link can open the workspace, sharing is appropriate only for low-stakes collaboration and teaching.

##### Guided tours introduce each plugin without requiring separate teaching materials

The previous version provided written online documentation but no in-application guidance. MolModa adds a guided tour system that introduces users to any plugin step by step. Each step of a tour highlights the relevant user-interface element and explains what the user should enter or select next. We expect this guided-tour system to be particularly useful for instructors and students in classroom settings, where the tour provides a structured introduction to each plugin without requiring the instructor to author parallel teaching materials.

#### Supplementary Text S2. Case study methods

The 25 analogs returned by the substructure search were loaded into the workspace with 3D atomic coordinates generated automatically by Wasm-compiled Open Babel, which also removed salts. To gauge whether any were already known binders, we used the bioassays plugin (*Compounds → Bioassays…*) to search PubChem for records reporting measured activity; none of the 25 returned a record. We protonated the protein and small-molecule structures at pH 7.4 using the protein-protonation (*Proteins → Protein Protonation…*) and compound-protonation (*Compounds → Compound Protonation…*) plugins, respectively. We defined the docking search region by applying *Regions → Region From Molecule(s)…* to the co-crystallized fragment and resizing the result to a cubic 20 × 20 × 20 Å volume. All docking runs used the default settings of the docking plugin (*Binding → Perform Docking/Scoring…*).

#### Supplementary Text S3. Second round of optimization: a similarity search improves the lead’s predicted affinity against $M^{pro}$

In the second round of optimization, we searched for close chemical analogs of the lead from the first round, CID154726600, that might bind the same pocket even more favorably. Using CID154726600 as the query, we ran the find-similar-compounds plugin (*Compounds → Find Similar Compounds…*) in 2D-similarity mode (Tanimoto similarity threshold of 0.9 and a cap of 250 hits), yielding ten analogs. Unlike the substructure search of the first round, which returned only larger compounds containing the full query molecule as a substructure, the 2D-similarity mode retrieves compounds by overall structural resemblance to the query. We protonated these ten analogs with the compound-protonation plugin (*Compounds → Compound Protonation…*) and docked them into the same protein and region used in the first round, with the same default settings.

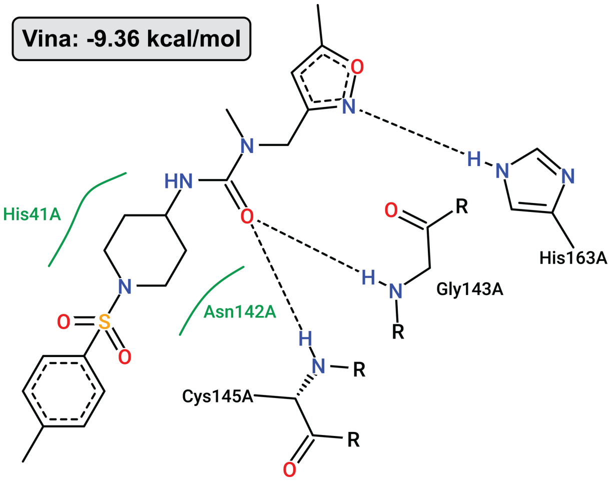

**Figure S1. Similarity-guided optimization of the lead CID154726600 against $M^{pro}$.** Interaction diagram (PoseView) of the optimized analog CID154705941, which reproduces the lead’s S1 anchoring to Gly143, Cys145, and His163 but directs its sulfonyl-bearing tosylpiperidine toward the catalytic His41, forming hydrophobic contacts with His41 and Asn142 rather than the lead’s S3/S4 hydrogen bonds.

As in the first round, we examined each analog’s top scoring pose and retained only those that preserved the U0P binding mode in the S1 subsite. Four analogs met this criterion: CID154705941, CID154725400, CID64245487, and CID154703311. Among these four, only CID154705941 surpassed the first-round lead (CID154726600) in predicted affinity (−9.36 kcal/mol, an improvement of 0.7 kcal/mol; Table S2).

We generated a PoseView diagram for CID154705941 (Figure S1) and compared it against the diagram for CID154726600 (Figure 2D). CID154705941 reproduces the S1 anchoring of CID154726600. Its central carbonyl oxygen also accepts hydrogen bonds from the Gly143 and Cys145 backbone amides, and its isoxazole nitrogen hydrogen-bonds to His163, the same three contacts that anchor CID154726600 (and the U0P parent fragment) in the catalytic pocket. Outside S1, the two compounds diverge. CID154726600 extends a sulfonamide into the S3/S4 region, where it hydrogen-bonds to the Arg188, Thr190, and Gln192 backbone and packs against Gln189. In contrast, CID154705941 carries an N-tosyl piperidine that points toward the catalytic His41 [19], making hydrophobic contacts with His41 and Asn142 rather than S3/S4 hydrogen bonds. Interestingly, despite forming none of those S3/S4 hydrogen bonds, CID154705941 has the more favorable predicted affinity (−9.36 versus −8.63 kcal/mol).

**Table S2**. Compounds identified in the similarity-based optimization of the lead CID154726600.

| Compound | Vina (kcal/mol) |
| --- | --- |
| CID154705941[a] | −9.36 |
| CID154726600[b] | −8.63 |
| CID154725400 | −8.13 |
| CID64245487 | −8.04 |
| CID154703311[c] | −7.65 |

Only compounds with docked poses that preserved the core U0P pose are shown.

[a] Best optimized analog; preserves the lead’s binding pose.

[b] Lead from the fragment-growing screen (Table 1), carried into this screen without redocking.

[c] Also retrieved in the fragment-growing screen (Table 1); the two scores come from separate docking runs.

#### Supplementary Text S4. Redocking benchmark on the Astex Diverse Set

The case study illustrates how the new tools work together, but it does not establish that poses computed in the browser reproduce experimentally determined binding modes. We therefore redocked the Astex Diverse Set, 85 protein/ligand complexes selected for structural quality and diversity [20], using MolModa's default parameters throughout.

##### Input preparation

We downloaded each Astex entry from the RCSB Protein Data Bank and split it mechanically, applying the same rule to every case rather than curating individual structures. We kept the first model of any entry containing several, reduced alternate locations to the first conformation per atom, and discarded water and crystallization additives, including buffer counterions. We assigned protein atoms to the receptor, wrote metal ions and organic cofactors to separate files, and took the ligand of interest as the first copy of the named chemical component in file order. We also renamed each ligand to the residue code LIG with element-numbered atom names, which leaves the atoms and coordinates untouched. Without this step, MolModa reads a ligand whose code matches a standard amino acid as part of the protein.

##### Protocol

For each case, we loaded the receptor and protonated it with the protein-protonation plugin, then loaded the metals and cofactors and protonated the cofactors as compounds. We merged protein, metals, and protonated cofactors into a single receptor molecule, since MolModa otherwise classifies cofactors as compounds and excludes them from the receptor. Finally, we loaded the ligand and protonated it at pH 7.4.

Docking used the compound-docking plugin with metals and protein-associated compounds counted as part of the receptor, a single pose retained per compound, and every other parameter left at its default: exhaustiveness 8, seed 1, nine modes, an energy range of 3 kcal/mol, and a limit of 15 rotatable bonds. The docking region was centered on the midpoint of the crystallographic ligand’s heavy-atom bounding box and sized to its extent plus 5 Å of padding on each side, subject to a floor of 12 Å per edge.

Poses were exported from the browser and compared to the crystallographic ligand by symmetry-corrected RMSD, computed with Open Babel’s obrms. Hydrogens were removed from both structures before the RMSD calculation, because the deposited ligands largely lack them. All runs used Chromium, driven by Playwright. The harness operated the application through its own interface, clicking menus and filling dialogs as a user would, rather than calling the underlying WebAssembly modules directly, so the measured accuracy is the same that a user would obtain.

#### Results

Eighty-four of the 85 cases produced a docked pose, and 81 produced a pose of the intact ligand that could be compared to the reference. Of those 81, 62 (76.5%) placed the top-scoring pose within 2 Å of the crystallographic position. The median RMSD was 0.79 Å, with quartiles of 0.40 Å and 1.80 Å, and the distribution was strongly bimodal: 48 cases fell below 1 Å, 14 between 1 and 2 Å, and 19 above 2 Å. Predicted affinities had a median of −9.02 kcal/mol and ranged from −15.05 to −4.62 kcal/mol.

Accuracy depended on the composition of the receptor. Entries whose deposited structure contained no non-solvent heteroatoms beyond the ligand itself were docked within 2 Å in 28 of 34 cases (82.4%), and entries that also carried an organic group such as a cofactor, glycan, or modified residue, with or without metal ions, in 24 of 31 cases (77.4%). Entries that carried metal ions but no organic group fared worse, at 10 of 16 (62.5%). Per-case RMSDs and predicted affinities are given in Table S1.

**Table S1.** Redocking results for the Astex Diverse Set.

| PDB | Ligand | RMSD (Å) | <2 Å | Score (kcal/mol) | Note |
| --- | --- | --- | --- | --- | --- |
| **1G9V** | RQ3 | 4.95 | no | -8.10 | |
| **1GKC** | NFH | 1.69 | yes | -7.01 | |
| **1GM8** | SOX | 3.52 | no | -8.28 | |
| **1GPK** | HUP | 0.20 | yes | -10.50 | |
| **1HNN** | SKF | 1.00 | yes | -8.82 | |
| **1HP0** | AD3 | 0.55 | yes | -9.60 | |
| **1HQ2** | PH2 | 0.36 | yes | -9.01 | |
| **1HVY** | D16 | — | — | -9.62 | ligand docked as a fragment |
| **1HWI** | 115 | 0.95 | yes | -8.23 | |
| **1HWW** | SWA | 0.26 | yes | -7.88 | |
| **1IA1** | TQ3 | 0.27 | yes | -8.80 | |
| **1IG3** | VIB | 0.92 | yes | -6.97 | |
| **1J3J** | CP6 | 0.34 | yes | -9.06 | |
| **1JD0** | AZM | 3.61 | no | -6.24 | |
| **1JJE** | BYS | 7.78 | no | -9.41 | |
| **1JLA** | TNK | 0.52 | yes | -11.93 | |
| **1K3U** | IAD | — | — | -9.67 | ligand docked as a fragment |
| **1KE5** | LS1 | 0.58 | yes | -9.60 | |
| **1KZK** | JE2 | 0.35 | yes | -12.84 | |
| **1L2S** | STC | 2.20 | no | -7.36 | |
| **1L7F** | BCZ | 0.38 | yes | -8.20 | |
| **1LPZ** | CMB | 0.49 | yes | -10.59 | |
| **1LRH** | NLA | 0.77 | yes | -7.98 | |
| **1M2Z** | DEX | 0.33 | yes | -12.84 | |
| **1MEH** | MOA | 3.13 | no | -7.43 | |

| | | | | | |
|---|---|---|---|---|---|
| **1MMV** | 3AR | 1.49 | yes | -7.01 | |
| **1MZC** | BNE | 1.18 | yes | -9.78 | |
| **1N1M** | A3M | 4.60 | no | -5.91 | |
| **1N2J** | PAF | 6.70 | no | -4.62 | |
| **1N2V** | BDI | 2.71 | no | -6.59 | |
| **1N46** | PFA | 0.32 | yes | -12.89 | |
| **1NAV** | IH5 | 0.35 | yes | -10.92 | |
| **1OF1** | SCT | 0.51 | yes | -9.46 | |
| **1OF6** | DTY | 0.62 | yes | -9.13 | |
| **1OPK** | P16 | 1.84 | yes | -12.42 | |
| **1OQ5** | CEL | 0.82 | yes | -8.85 | |
| **1OWE** | 675 | 1.76 | yes | -8.07 | |
| **1OYT** | FSN | 0.30 | yes | -11.75 | |
| **1P2Y** | NCT | 4.34 | no | -7.11 | |
| **1P62** | GEO | 0.27 | yes | -8.17 | |
| **1PMN** | 984 | 0.58 | yes | -10.25 | |
| **1Q1G** | MTI | 0.50 | yes | -8.82 | |
| **1Q41** | IXM | 6.79 | no | -10.01 | |
| **1Q4G** | BFL | 0.30 | yes | -10.46 | |
| **1R1H** | BIR | — | — | -9.13 | ligand docked as a fragment |
| **1R55** | 097 | 2.66 | no | -6.41 | |
| **1R58** | AO5 | 3.42 | no | -8.27 | |
| **1R9O** | FLP | 1.72 | yes | -8.72 | |
| **1S19** | MC9 | 0.44 | yes | -12.89 | |
| **1S3V** | TQD | 0.38 | yes | -9.52 | |
| **1SG0** | STL | 1.26 | yes | -10.82 | |
| **1SJ0** | E4D | 0.50 | yes | -12.01 | |
| **1SQ5** | PAU | 5.77 | no | -5.99 | |
| **1SQN** | NDR | 0.25 | yes | -11.15 | |
| **1T40** | ID5 | 0.24 | yes | -11.53 | |
| **1T46** | STI | 0.23 | yes | -15.05 | |
| **1T9B** | 1CS | 0.37 | yes | -9.19 | |
| **1TOW** | CRZ | 1.24 | yes | -8.03 | |
| **1TT1** | KAI | 0.47 | yes | -7.92 | |
| **1TZ8** | DES | 0.41 | yes | -8.32 | |
| **1U1C** | BAU | 1.72 | yes | -9.46 | |
| **1U4D** | DBQ | 1.20 | yes | -8.10 | |
| **1UML** | FR4 | 1.30 | yes | -10.25 | |
| **1UNL** | RRC | 0.50 | yes | -9.15 | |
| **1UOU** | CMU | 4.81 | no | -7.89 | |
| **1V0P** | PVB | 1.42 | yes | -8.45 | |
| **1V48** | HA1 | 0.87 | yes | -8.37 | |
| **1V4S** | MRK | 0.39 | yes | -9.49 | |
| **1VCJ** | IBA | 1.36 | yes | -7.78 | |
| **1W1P** | GIO | 3.60 | no | -5.33 | |
| **1W2G** | THM | 0.76 | yes | -8.64 | |
| **1X8X** | TYR | 5.56 | no | -6.89 | |
| **1XM6** | 5RM | 1.13 | yes | -8.25 | |
| **1XOQ** | ROF | 0.79 | yes | -8.98 | |
| **1XOZ** | CIA | 0.28 | yes | -12.46 | |
| **1Y6B** | AAX | 0.93 | yes | -9.86 | |
| **1YGC** | 905 | 3.88 | no | -9.71 | |
| **1YQY** | 915 | 0.47 | yes | -9.99 | |
| **1YV3** | BIT | — | — | — | compound skipped |
| **1YVF** | PH7 | 0.84 | yes | -9.03 | |

| | | | | |
|---|---|---|---|---|
| **1YWR** | LI9 | 0.44 | yes | -9.99 |
| **1Z95** | 198 | 0.61 | yes | -11.09 |
| **2BM2** | PM2 | 0.42 | yes | -8.82 |
| **2BR1** | PFP | 7.15 | no | -8.38 |
| **2BSM** | BSM | 0.51 | yes | -9.73 |

Symmetry-corrected heavy-atom RMSD between the top-scoring docked pose and the crystallographic ligand, with the predicted affinity. Where an entry contains more than one copy of the ligand, the first copy in file order was taken. Cases without an RMSD produced no pose of the intact ligand, or the compound was skipped.

#### Supplementary Text S5. Comparison inclusion and exclusion criteria

Beyond the criteria named in the main text, we considered only tools described in a peer-reviewed publication from 2020 or later, which keeps the comparison current. We excluded (1) desktop applications, (2) reverse-docking and target-fishing tools, (3) tools restricted to specialized receptor types, (4) tools that took an unreasonable amount of time to complete, and (5) tools whose web instances were not accessible or functional (per our expert assessment) at the time of writing. We also excluded deep-learning structure-prediction and co-folding tools (e.g., AlphaFold 3 [21], Boltz-2 [22], Chai-1 [23]), whose methodology differs fundamentally from conventional docking.

**Table S3.** Feature comparison between MolModa 2026 and other related browser-accessible docking tools.

| Feature | MolModa | SwissDock 2024 | CB-Dock3 | SeamDock | PrankWeb 4 | Proteins*Plus* |
|---|---|---|---|---|---|---|
| **Deployment** | | | | | | |
| Host location | Browser | Switzerland | China | France | Czech Rep. | Germany |
| Commercial use | Yes | Yes | ?[a] | ?[a] | ?[a] | Yes |
| Open source | Yes | No | No | Yes | Yes | No |
| **Data privacy** | | | | | | |
| Data leaves device | No[b] | Yes | Yes | Yes | Yes | Yes |
| Data-retention policy | N/A | 7 days | 1 day | 7 days | 5 years | ? |
| **Docking engine** | | | | | | |
| Available engines | Vina | Attracting Cavities 2.0, Vina | FitDock, Vina | AutoDock, Vina, Smina, Qvina | Vina | JAMDA |
| Multi-compound docking | Yes | No | No | No | No | Partial[c] |
| **Compound preparation** | | | | | | |
| Protonation | Yes | Yes[d] | Yes[d] | No | Yes[d] | Yes |
| 3D coordinate generation | Yes | Yes | Yes | Yes | Yes | Yes |
| 2D structure editor | Yes | Yes | Yes | No | No | No |
| **Compound database integration** | | | | | | |
| Single-compound import | Yes | Yes | No | No | No | No |
| Similarity search | Yes | No | No | No | No | Yes |
| PubChem annotation | Yes | No | No | No | No | No |
| **Protein analysis** | | | | | | |
| Protonation | Yes | Yes | Yes | Yes | Yes | Yes |
| Pocket detection | Yes | No | Yes | No | Yes | Yes |
| PDB search | Yes | No | No | No | No | No |
| Structural alignment | Yes | No | No | No | No | Yes |
| **Region definition** | | | | | | |
| Manual docking region | Yes | Yes | Yes | Yes | Yes[e] | Yes |
| Region from molecule | Yes | No | No | No | No | Yes |
| **Visualization and analysis** | | | | | | |
| Sequence viewer | Yes | No | Yes | No | Yes | No |
| Interaction diagrams | Yes[f] | Yes | Yes | Yes | No | Yes |
| **Maintenance** | | | | | | |
| Last update | 2026 | 2024 | 2026 | 2021 | 2025 | 2025 |

[a] Question marks indicate information we could not determine from documentation or publications.

[b] MolModa’s core workflow (structure preparation, docking, and core visualization) runs entirely on the user’s device. Optional plugins transmit data to external services only with explicit, revocable user permission.

[c] Allows docking of up to five compounds.

[d] Automatically adds hydrogen atoms but does not account for pH.

[e] Allows the user to select among several predicted pockets to use as a docking region.

[f] Via PoseView, provided by the Proteins*Plus* server.

#### Availability and requirements

**Project name:** MolModa 2026

**Project home page:** https://molmoda.org

**Source code repository:** https://github.com/durrantlab/molmoda

**Archived version:** DOI 10.5281/zenodo.21795604

**Operating system(s):** Platform independent

**Programming language:** MolModa is written in TypeScript. The bundled scientific components are written in C and C++ (Open Babel, reduce, fpocket3, US-align, and AutoDock Vina) and compiled to WebAssembly with Emscripten.

**Other requirements:** A modern web browser with WebAssembly support. MolModa 2026 has been tested in Chrome 150.0.7871.49, Firefox 152.0.6, and Safari 26.0.1. No installation, plugin, user account, or registration is required.

**License:** GNU General Public License, version 2 only (GPL-2.0-only).

**Any restrictions to use by non-academics:** None. MolModa 2026 is free for academic and commercial use.

**Third-party components:** MolModa bundles WebAssembly builds of Open Babel (GPL-2.0), reduce (which incorporates code developed at the University of California, San Francisco), fpocket 3 (MIT), US-align (permissive, attribution required), AutoDock Vina (Apache-2.0), and RDKit (BSD-3-Clause). Full license texts are provided in the THIRD-PARTY-LICENSES.md file in the source repository.

#### References

1. Jiang, C., Jin, X., Dong, Y. *et al.* (2016) Kekule.js: An Open Source JavaScript Chemoinformatics Toolkit. *J Chem Inf Model*, **56**, 1132-1138.
http://dx.doi.org/10.1021/acs.jcim.6b00167
http://www.ncbi.nlm.nih.gov/pubmed/27243272

2. Kochnev, Y., Ahmed, M., Maldonado, A.M. *et al.* (2024) MolModa: accessible and secure molecular docking in a web browser. *Nucleic Acids Res*, **52**, W498-W506.
http://dx.doi.org/10.1093/nar/gkae406
http://www.ncbi.nlm.nih.gov/pmc/articles/PMC11223821
http://www.ncbi.nlm.nih.gov/pubmed/38783339

3. O'Boyle, N.M., Banck, M., James, C.A. *et al.* (2011) Open Babel: An open chemical toolbox. *J Cheminform*, **3**, 33.
http://dx.doi.org/10.1186/1758-2946-3-33
http://www.ncbi.nlm.nih.gov/pmc/articles/PMC3198950
http://www.ncbi.nlm.nih.gov/pubmed/21982300

4. Word, J.M., Lovell, S.C., Richardson, J.S. *et al.* (1999) Asparagine and glutamine: using hydrogen atom contacts in the choice of side-chain amide orientation. *J Mol Biol*, **285**, 1735-1747.
http://dx.doi.org/10.1006/jmbi.1998.2401

http://www.ncbi.nlm.nih.gov/pubmed/9917408

5. Zhang, C. and Pyle, A.M. (2022) A unified approach to sequential and non-sequential structure alignment of proteins, RNAs, and DNAs. *iScience*, **25**, 105218.
http://dx.doi.org/10.1016/j.isci.2022.105218
http://www.ncbi.nlm.nih.gov/pmc/articles/PMC9557024
http://www.ncbi.nlm.nih.gov/pubmed/36248743

6. Zhang, C., Shine, M., Pyle, A.M. *et al.* (2022) US-align: universal structure alignments of proteins, nucleic acids, and macromolecular complexes. *Nat Methods*, **19**, 1109-1115.
http://dx.doi.org/10.1038/s41592-022-01585-1
http://www.ncbi.nlm.nih.gov/pubmed/36038728

7. Amaro, R.E., Baudry, J., Chodera, J. *et al.* (2018) Ensemble Docking in Drug Discovery. *Biophys J*, **114**, 2271-2278.
http://dx.doi.org/10.1016/j.bpj.2018.02.038
http://www.ncbi.nlm.nih.gov/pmc/articles/PMC6129458
http://www.ncbi.nlm.nih.gov/pubmed/29606412

8. Le Guilloux, V., Schmidtke, P. and Tuffery, P. (2009) Fpocket: an open source platform for ligand pocket detection. *BMC Bioinformatics*, **10**, 168.
http://dx.doi.org/10.1186/1471-2105-10-168
http://www.ncbi.nlm.nih.gov/pmc/articles/PMC2700099
http://www.ncbi.nlm.nih.gov/pubmed/19486540

9. Kochnev, Y. and Durrant, J.D. (2022) FPocketWeb: protein pocket hunting in a web browser. *J Cheminform*, **14**, 58.
http://dx.doi.org/10.1186/s13321-022-00637-0
http://www.ncbi.nlm.nih.gov/pmc/articles/PMC9414105
http://www.ncbi.nlm.nih.gov/pubmed/36008829

10. Kochnev, Y., Hellemann, E., Cassidy, K.C. *et al.* (2020) Webina: an open-source library and web app that runs AutoDock Vina entirely in the web browser. *Bioinformatics*, **36**, 4513-4515.
http://dx.doi.org/10.1093/bioinformatics/btaa579
http://www.ncbi.nlm.nih.gov/pmc/articles/PMC7575045
http://www.ncbi.nlm.nih.gov/pubmed/32559277

11. Drwal, M.N., Agama, K., Wakelin, L.P. *et al.* (2011) Exploring DNA topoisomerase I ligand space in search of novel anticancer agents. *PLoS One*, **6**, e25150.
http://dx.doi.org/10.1371/journal.pone.0025150
http://www.ncbi.nlm.nih.gov/pmc/articles/PMC3178613
http://www.ncbi.nlm.nih.gov/pubmed/21966440

12. Kim, S., Chen, J., Cheng, T. *et al.* (2025) PubChem 2025 update. *Nucleic Acids Res*, **53**, D1516-D1525.
http://dx.doi.org/10.1093/nar/gkae1059
http://www.ncbi.nlm.nih.gov/pmc/articles/PMC11701573
http://www.ncbi.nlm.nih.gov/pubmed/39558165

13. Burley, S.K., Bhatt, R., Bhikadiya, C. *et al.* (2025) Updated resources for exploring experimentally-determined PDB structures and Computed Structure Models at the RCSB Protein Data Bank. *Nucleic Acids Res*, **53**, D564-D574.
http://dx.doi.org/10.1093/nar/gkae1091
http://www.ncbi.nlm.nih.gov/pmc/articles/PMC11701563

http://www.ncbi.nlm.nih.gov/pubmed/39607707

14. Ehrt, C., Schulze, T., Graef, J. *et al.* (2025) ProteinsPlus: a publicly available resource for protein structure mining. *Nucleic Acids Res*, **53**, W478-W484.
http://dx.doi.org/10.1093/nar/gkaf377
http://www.ncbi.nlm.nih.gov/pmc/articles/PMC12230695
http://www.ncbi.nlm.nih.gov/pubmed/40326518

15. Landrum, G., Tosco, P., Kelley, B. *et al.* (2022). RDKit.
http://dx.doi.org/10.5281/zenodo.6961488

16. Moreau, M. (2026). 2022.03.5 ed. RDKit.

17. Stierand, K. and Rarey, M. (2010) PoseView--molecular interaction patterns at a glance. *J Cheminform*, **2**, P50.
http://dx.doi.org/10.1186/1758-2946-2-S1-P50
http://www.ncbi.nlm.nih.gov/pmc/articles/PMC2867186

18. Rego, N. and Koes, D. (2015) 3Dmol.js: molecular visualization with WebGL. *Bioinformatics*, **31**, 1322-1324.
http://dx.doi.org/10.1093/bioinformatics/btu829
http://www.ncbi.nlm.nih.gov/pmc/articles/PMC4393526
http://www.ncbi.nlm.nih.gov/pubmed/25505090

19. Douangamath, A., Fearon, D., Gehrtz, P. *et al.* (2020) Crystallographic and electrophilic fragment screening of the SARS-CoV-2 main protease. *Nat Commun*, **11**, 5047.
http://dx.doi.org/10.1038/s41467-020-18709-w
http://www.ncbi.nlm.nih.gov/pmc/articles/PMC7542442
http://www.ncbi.nlm.nih.gov/pubmed/33028810

20. Hartshorn, M.J., Verdonk, M.L., Chessari, G. *et al.* (2007) Diverse, high-quality test set for the validation of protein-ligand docking performance. *J Med Chem*, **50**, 726-741.
http://dx.doi.org/10.1021/jm061277y
http://www.ncbi.nlm.nih.gov/pubmed/17300160

21. Abramson, J., Adler, J., Dunger, J. *et al.* (2024) Accurate structure prediction of biomolecular interactions with AlphaFold 3. *Nature*, **630**, 493-500.
http://dx.doi.org/10.1038/s41586-024-07487-w
http://www.ncbi.nlm.nih.gov/pmc/articles/PMC11168924
http://www.ncbi.nlm.nih.gov/pubmed/38718835

22. Passaro, S., Corso, G., Wohlwend, J. *et al.* (2025) Boltz-2: Towards Accurate and Efficient Binding Affinity Prediction. *bioRxiv*.
http://dx.doi.org/10.1101/2025.06.14.659707
http://www.ncbi.nlm.nih.gov/pmc/articles/PMC12262699
http://www.ncbi.nlm.nih.gov/pubmed/40667369

23. Boitreaud, J., Dent, J., McPartlon, M. *et al.* (2024) Chai-1: Decoding the molecular interactions of life. *bioRxiv*.
http://dx.doi.org/10.1101/2024.10.10.615955
